# A random matrix theory of cellular memory

**DOI:** 10.64898/2026.12.18.775290

**Authors:** Andrea Cavagna, Alessandro Corsi, Giuseppe Giannicola, Irene Giardina, Tomás S. Grigera, Stefania Melillo, Biagio Palmisano, Leonardo Parisi, Mara Riminucci, Francesco Saverio Rotondi

## Abstract

Cellular memory is determined by the transmission of thousands of regulatory factors from mother to daughter, each of them potentially influencing the others, making the complexity of the problem staggering. But do we actually need to know the values of all these couplings to predict cellular memory? A seventy-year-old anomaly in cell lineages suggests that we may not: cell-cycle time correlations within the same generation are far stronger than those between different generations, a paradox consistently observed in a vast array of systems, pointing to a cellular memory largely indifferent to the specific values of the inheritance couplings. Here, by tracking lineages of primary human bone marrow stromal cells to unprecedented depth and precision, we show that the kin paradox is a very general consequence of irreversibility in high dimension, thus justifying a random-matrix theory of cell-state memory. The theory reproduces the correlation data remarkably well, requiring no knowledge of the actual couplings, but only a few biological traits: weak self-talk, strong and directional cross-talk. It also yields a parameter-free prediction—cousins are just sisters squared—which we find satisfied across very diverse cell types. Finally, we demonstrate that the experimental sister–grandmother correlation gap gives a direct measure of the entropy production rate of inheritance, nearly one bit per division in primary bone marrow stromal cells.

## Introduction

Cellular memory—namely how dividing cells pass their internal state on to their progeny—is a central problem in cell biology, with consequences from embryonic development to tissue regeneration and cancer [1–3]. Cell-state inheritance, however, is determined by a *huge* number of epigenetic, transcriptional and biochemical factors, and by their couplings, which measure how strongly each factor in the mother influences those in the daughter. Specifying all these quantities seems hopeless; can the problem be simplified?

Time-lapse microscopy [4] offers a way in, as it can produce deep lineages and kin correlations, probing cell states that are not directly accessible [5]. Since the earliest studies [6, 7], these correlations have presented a puzzling yet remarkably consistent picture: the cell-cycle times of cousins are far more correlated than those of mother and daughter, and more generally correlations within a generation are much stronger than those across generations. This *kin paradox* takes the same form in cell types very different from each other, ranging from bacteria to mammalian cells, including primary and cancer cell lines. Such universality suggests an underlying cause that largely transcends the molecular details.

The problem, then, seems amenable to simplification; the question is how. Two routes are available, and they sacrifice opposite things. The standard approach gives up dimensionality and saves specificity, retaining only a *few* clear biological mechanisms; the right mechanisms must be guessed system by system, and no model has so far accounted for the general pattern of kin correlations [8–16]. Here we show that the better strategy is the opposite: dimensionality matters far more than specificity, hence the number of factors must be kept *very large*, while it is not essential to specify what they are, nor how they are coupled. Thus, in the spirit of May’s approach to complex ecosystems [17], we describe the hereditary transmission of the cell state through a large random matrix, drawn from an ensemble defined by just a handful of biological traits. The resulting theory not only explains the kin paradox at a very general level, but also gives a quantitative account of new lineage data that we obtained on primary human bone marrow stromal cells (BMSCs). Finally, our theory yields a parameter-free prediction, which we successfully test on fourteen widely different biological systems.

### The naive expectation about kin similarity

The mother-to-daughter transmission of the cell state cannot be perfect, due to various sources of stochasticity, hence we expect the kin correlation between the division times of two cells to decay by the same amount at each mother–daughter step separating them on the lineage. A very simple inheritance model helps to fix ideas: the fluctuation *x* of the cell-cycle time is passed from the mother *m* to the two daughters, *d*_1_, *d*_2_, with an accuracy *q <* 1, plus some stochastic noise,

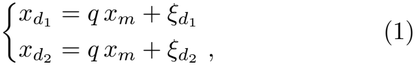

where the noise has variance ⟨*ξ*_*a*_*ξ*_*b*_⟩ = *λ*^2^*δ*_*ab*_. In a stationary lineage 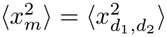, so that the Pearson correlation between mother and daughter, 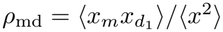, is equal to the accuracy itself, *ρ*_md_ = *q*. Sisters and cousins are separated by two and four steps respectively (Fig.1), so that 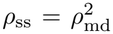 and 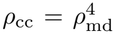; according to this rather naive model, the general correlation between two cells separated by *u* steps up and *d* steps down is therefore given by,

**FIG. 1.**
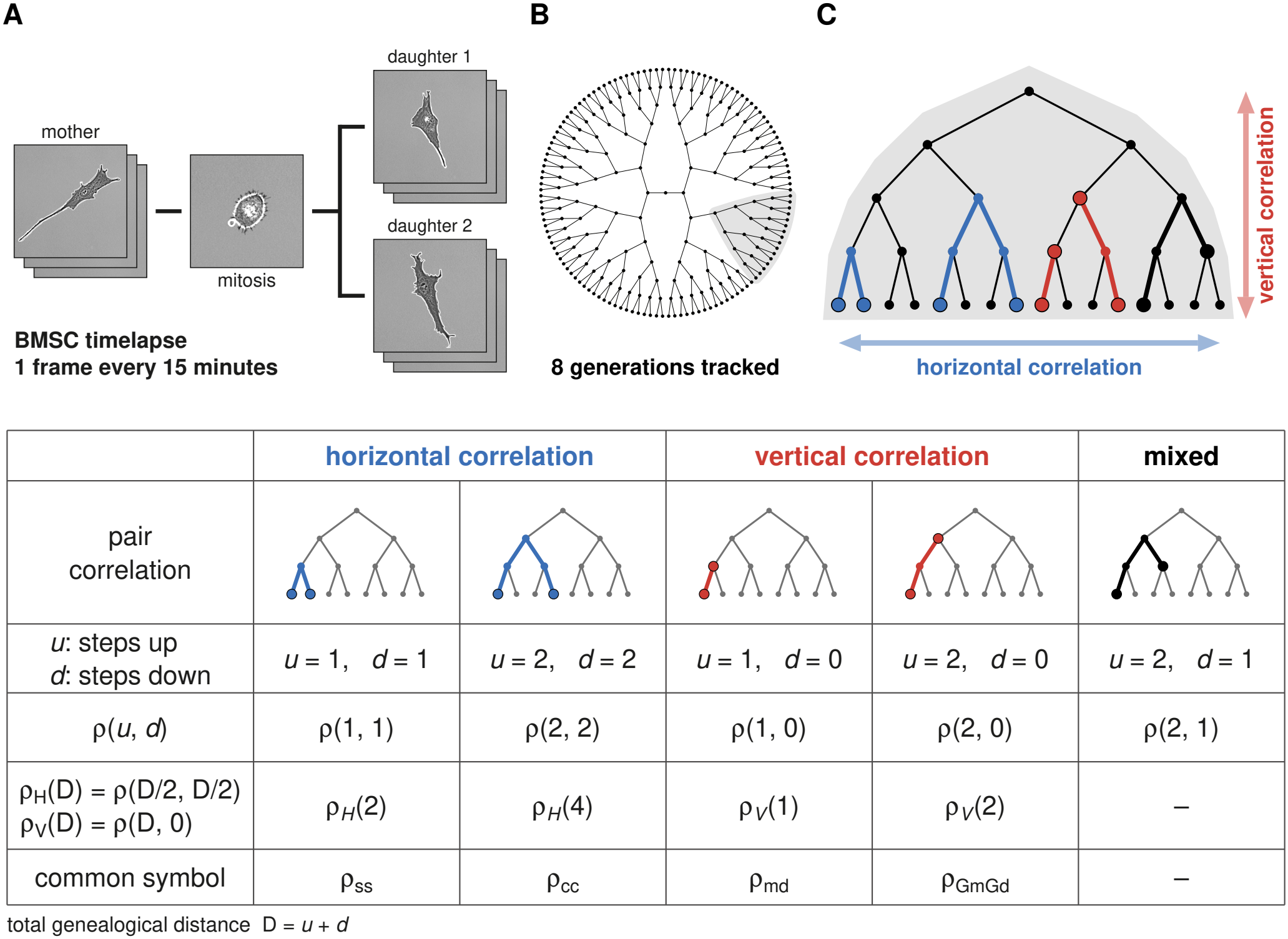
From time-lapse to kin correlations. **(A)** 32 colonies of primary BMSCs were imaged by phase-contrast time-lapse microscopy, starting from a single root cell, always plated within passage 3. **(B)** Each lineage is tracked up to the birth of the eighth generation, so that division times are available up to the seventh generation (cells are nodes in this representation). **(C)** Horizontal correlations connect cells of the same generation (sisters, cousins, second cousins, etc.); vertical correlations connect a cell with one of its ancestors (mother, grandmother, great-grandmother, etc.); all other pairs (e.g. aunt–niece) are mixed. **(Table)** A correlation pair is identified by the number of generations *u* one has to go *up* from the first cell to reach the closest common ancestor, and the number of generations *d* one has to go *down* from the ancestor to reach the second cell, with the convention *u* ≥ *d*. The Pearson correlation between the cell-cycle times is denoted *ρ*(*u, d*), where *D* = *u* + *d* is the total genealogical distance. The same kin pair occurs at different levels of the tree, and correlations are averaged over all occurrences.

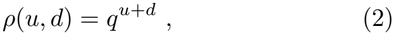

hence it depends only on the total genealogical distance, *D* = *u* + *d*, and not on the specific way the steps are taken on the tree.

### The kin paradox

As Powell first discovered in his pioneering experiments on bacteria [6], and as every experiment of the past seven decades has confirmed [7, 10– 16, 18], this naive expectation is emphatically violated by actual biological lineages: not only 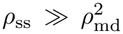 and 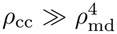, in blatant contradiction with (2), but—very surprisingly—experiments report that *ρ*_cc_ ≫ *ρ*_md_. How is *that* possible? Cells that only have the grandmother in common, separated by four mother–daughter steps, are more akin than a daughter to her mother! This seems positively bizarre, whence the paradox.

We present here new experimental data on human primary BMSCs, a well-characterized population of skeletal stem and progenitor cells [19, 20]. Our dataset probes the kin paradox at an unprecedented level of depth and resolution: we measure 26 kin correlation pairs, out to *D* = 12, in 32 lineages (Fig.2 and Methods—the deepest set published so far on mammalian cells reported 9 pairs out to *D* = 6 [14]). These data show that even *second* and *third* cousins (*D* = 6 and *D* = 8) are more correlated than mother and daughter (*D* = 1). In fact, BMSC data are deep enough to state the paradox at the level of *functions*, rather than of a handful of correlations. Let us call *horizontal* the correlation between two cells belonging to the same generation, *ρ*_H_(*D*) = *ρ*(*D/*2, *D/*2), and *vertical* that between two cells one of which is a direct descendant of the other, *ρ*_V_(*D*) = *ρ*(*D*, 0) (Fig.1). Equation (2) predicts the two to be the same, *ρ*_H_(*D*) = *ρ*_V_(*D*), whereas BMSC data show that horizontal correlations are much larger than vertical ones, at all distances (Fig.2),

**FIG. 2.**
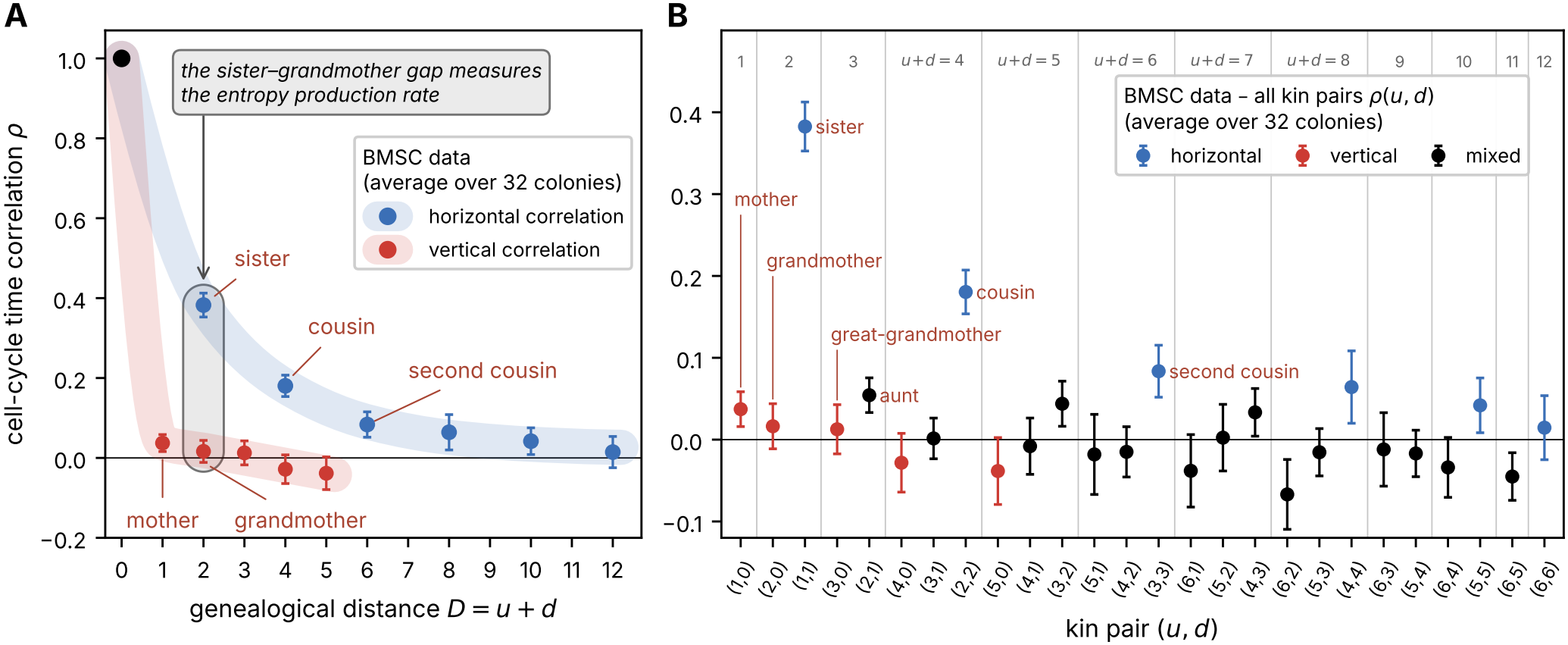
Kin paradox on the BMSC dataset. **(A)** Experimental horizontal (blue) and vertical (red) correlations of the cell-cycle time in human primary BMSCs, as a function of the total genealogical distance *D*; at *D* = 0 the correlation is 1 by definition. Bands are guides to the eye. Horizontal correlations decay slowly and remain sizeable over many generations, while vertical correlations are small already at *D* = 1. In high dimension, the gap between sister and grandmother correlations is a measure of the entropy production rate. **(B)** All BMSC kin correlations *ρ*(*u, d*), ordered by total genealogical distance: within each sector of constant *D* the horizontal pair is always the highest and the vertical one the lowest, which is the kin paradox. All correlations are averaged over 32 colonies from 11 independent experiments, carried out over two years; error bars are the larger of the standard error across colonies and the error propagated from the colony-by-colony estimates (see Methods).

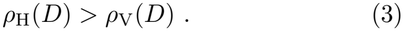

Inequality (3) is the general form of the kin paradox, and the one we shall use throughout the rest of this work.

The most natural step beyond model (1)—and still a standard strategy—rests on the observation that sisters are a special pair of cells, as they share part of their state at birth: a factor fluctuating during the mother’s cycle is passed on to both daughters at nearly the same value, raising *ρ*_ss_, while that same fluctuation erodes the memory of the mother’s own cycle time, lowering *ρ*_md_. This idea was formalized in [8, 9] by introducing correlated sisters’ noise (CSN) into the one-dimensional dynamics of (1): when 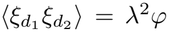, the sisters’ shared noise, *φ*, can be used to match the experimental value of *ρ*_ss_, which thus becomes the second parameter of the model, besides *q* = *ρ*_md_. In this way, how large *ρ*_ss_ is with respect to *ρ*_md_ is just a matter of parameters, while the nontrivial prediction of CSN becomes: 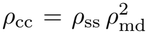 [9]. But this relation implies *ρ*_cc_ *< ρ*_md_, exactly the opposite of the kin paradox! In fact, experiments consistently show that 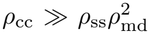 [10, 15]; in BMSC data *ρ*_cc_ = 0.18, while 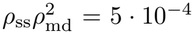. The only way to account for cousins would be to add a further parameter, *φ*_cc_, tuned to set *ρ*_cc_ to its experimental value; but this would be pointless: unlike sisters, cousins are born at two distinct divisions, so there is no shared event that could justify such a noise, and the whole operation would merely turn the quantities we are supposed to predict into parameters of the model. In conclusion, CSN alone does not resolve the kin paradox (see Supplemental Material (SM), Sec. 2.2.1 for a CSN fit of all BMSC correlation pairs).

### The multi-dimensional model

As several authors have noted [5, 14, 15], there is only so much we can do as long as we try to write a hereditary dynamics directly for the phenotype. In fact, the fluctuation of the division time, *x* = *τ* − ⟨*τ*⟩, is determined by *many* factors regulating the cell state, and these hidden factors are the ones actually transmitted by inheritance. This means that we must go from a one-dimensional hereditary dynamics to a multi-dimensional one. Let us call **y** = {*y*_1_, …, *y*_*M*_} the vector of the *M* factors regulating the cell-cycle time. The simplest model then is one in which the state vector **y** is subject to the same linear hereditary dynamics described above, namely [14, 15],

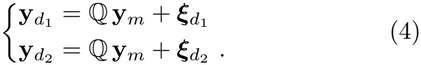

Through the *inheritance matrix*, ℚ, each factor of the daughter becomes a linear combination of the factors of the mother, plus some noise.^1^ The noise—which now has dimension *M* —is completely uncorrelated and isotropic in the cell-state space, ⟨*ξ*_*a,i*_*ξ*_*b,j*_⟩ = *λ*^2^*δ*_*ab*_*δ*_*ij*_. Finally, a vector **f** = {*f*_1_, …, *f*_*M*_} determines the linear connection between the cell-state factors and the phenotype,

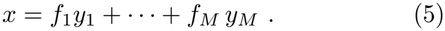

In this model, the Pearson correlation of the division times of two cells separated by *u* steps up and *d* steps down is given by (SM Sec. 4.3—[14, 15]),

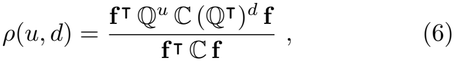

where *C*_*ij*_ = ⟨*y*_*i*_*y*_*j*_⟩ is the equal-generation correlation matrix of the cell-state factors (the symbol ^⊺^ denotes the transpose). In one dimension everything is a scalar, ℚ = *q*, whence we recover *ρ*(*u, d*) = *q*^*u*+*d*^. On the other hand, in dimension larger than one the correlation may depend on the specific way the *u* + *d* steps are taken.

### Irreversibility

In the specific cases of horizontal and vertical correlations, Eq. (6) becomes,

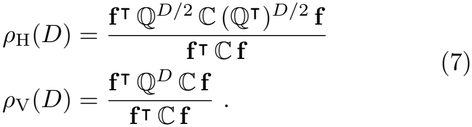

From these two equations we can read a key result,

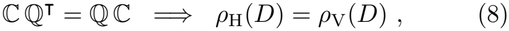

or, more generally, *ρ*(*u, d*) = *h*(*u* + *d*), namely, *no kin paradox*. Interestingly, ℂℚ^⊺^ = ℚℂ is the general condition satisfied by a *time-reversible* dynamical process: in a stationary cell lineage, reversibility means that—given a pair of consecutive cell states—the joint probability of observing them in the forward order (mother to daughter) and in the backward one (daughter to mother) is the same. A consequence of time reversibility is that sisters— one step backward and one step forward in time—should be exactly as correlated as grandmother and granddaughter, two steps forward.^2^ Therefore, reversibility implies that horizontal and vertical correlations must be identical. But experiments tell us that they are not, hence the long-standing kin paradox is the experimental fingerprint of hereditary irreversibility,

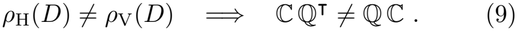

When the noise is isotropic, the reversibility condition reduces to a simpler property of the inheritance matrix alone, namely ℚ^⊺^ = ℚ (SM Sec. 4.5). The kin paradox therefore implies that the daughter’s recombination of the mother’s regulatory factors is non-symmetric.

It is important to understand that such irreversibility has nothing to do with the fact that *one* mother produces *two* daughters; what we are describing here is not related to the irreversible bifurcation process responsible for the increase in the total number of cells [22]. Imagine the— slightly dystopian—case in which at each mitosis one of the two daughters dies: in such a purely vertical lineage there would be no proliferation, no sisters, cousins or any other horizontal family member, so we would not be able to compare vertical to horizontal correlations; yet, if ℚ^⊺^ ≠ ℚ, irreversibility would still be present in the hereditary dynamics. Hence, the bifurcating nature of the lineage is not the cause of irreversibility, but rather the probe allowing us to uncover it.

### Low-dimensional approach

Since the dimension *M* determines the number of parameters of model (4), it seems a good idea to adopt a low-dimensional approach, starting from *M* = 2, the smallest dimension at which ℚ^⊺^ ≠ ℚ makes sense. Biologically, this amounts to assuming that the many factors determining the cell state reduce to a couple of regulatory *mechanisms*. A two-dimensional linear model with correlated sisters’ noise (2×2-CSN, 5 parameters [14, 15]), however, does not fare well on our BMSC dataset (Fig.3A,B and SM Sec. 5.4). One may object to the linearity of the model and try a nonlinear—but still low-dimensional—dynamics. This is the case of the kicked cell cycle model (KCCM, 6 parameters), in which a circadian clock modulates the cell cycle [10, 13]. We find, however, that the KCCM cannot fit the BMSC data either (Fig.3A,B, SM Sec. 3.1); moreover, KCCM predicts oscillations of the cell-cycle time that we do not find in the BMSC data (SM Sec. 3.1).

**FIG. 3.**
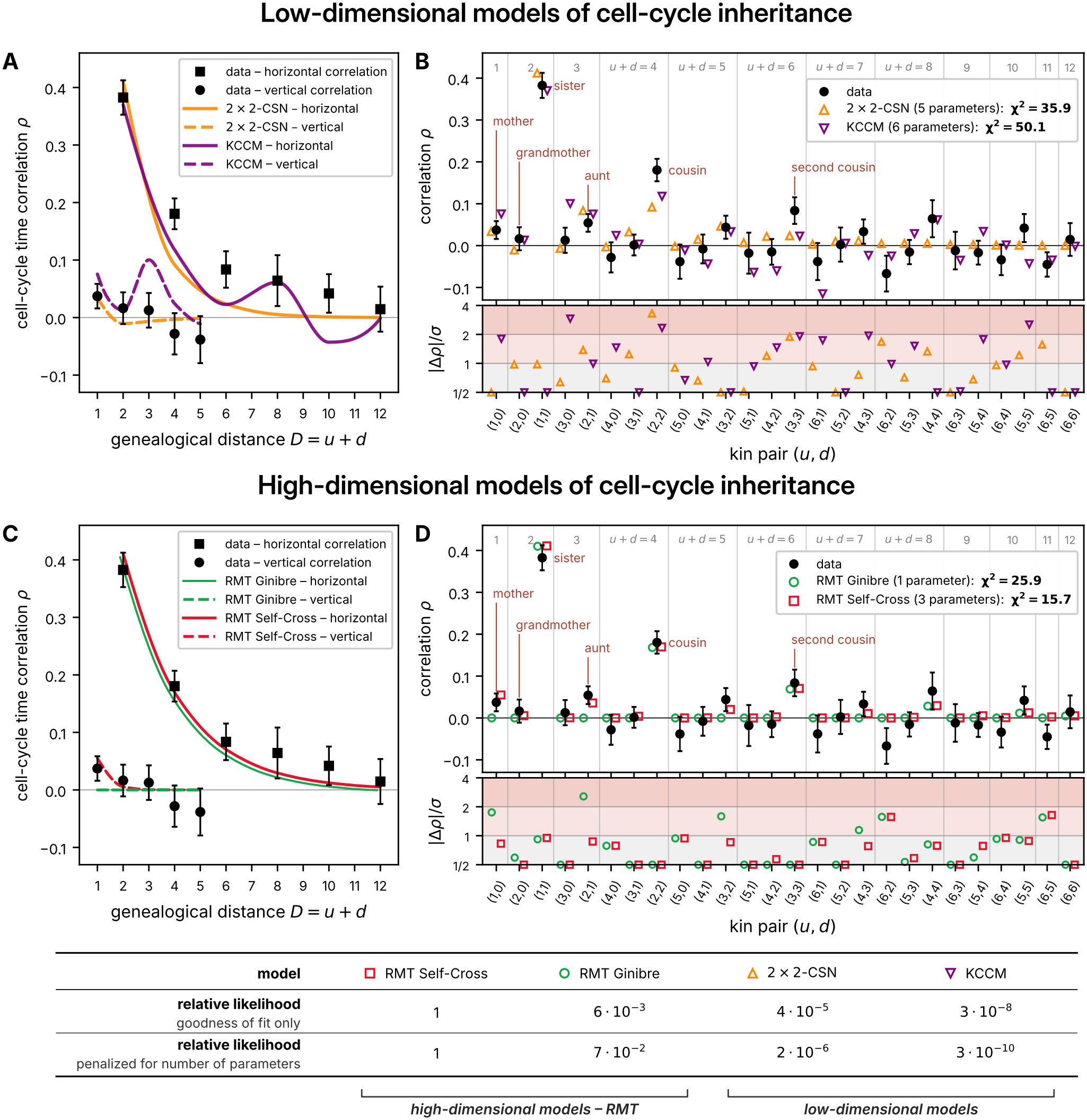
Low- vs high-dimensional models of cell-cycle inheritance. **(A, C)** Horizontal (squares) and vertical (circles) correlations of BMSC cell-cycle times vs genealogical distance *D* = *u* + *d*, with the best fits of low-dimensional (A: linear 2 × 2-CSN; nonlinear circadian KCCM) and high-dimensional models (C: RMT Ginibre; RMT Self-Cross). Lines connect model predictions at integer *D*; solid: horizontal, dashed: vertical; in (C) the horizontal Ginibre correlation is slightly offset for visibility, as it is nearly identical to the Self-Cross one. **(B, D)** All 26 kin-pair correlations *ρ*(*u, d*) (black) and model predictions (open symbols, slightly offset horizontally for clarity); the legend gives the number of fitted parameters and the *χ*^2^ of each fit. Bottom strips: discrepancy |Δ*ρ*|/*σ* on a log_2_ scale; shaded bands mark 1*σ* and 2*σ*; values below *σ/*2 are drawn on the bottom edge. **Table:** Relative likelihood with respect to the best model (RMT Self-Cross), from the *χ*^2^ only and penalized for the number of parameters with the small-sample corrected Akaike criterion (see Methods).

### High-dimensional approach

If one assumes a low-dimensional cell state, everything depends on the specifics of ℚ: different matrices produce different results, including horizontal correlations *smaller* than vertical ones, which clashes with the universality of the kin paradox. We argue here for a different approach. Given our fundamental ignorance about the values of the inheritance couplings, we make no assumptions about how they reduce to a few mechanisms and accept the fact that the vector {*y*_1_, …, *y*_*M*_} corresponds to *all* epigenetic, transcriptional and biochemical factors regulating the cell cycle. Surprisingly, once we surrender to a *very* high-dimensional cell state, instead of becoming intractable (an infinite number of parameters!), the problem simplifies enormously: the kin paradox emerges as a very general phenomenon and the number of free parameters becomes *smaller* than in low-dimensional models, yet giving a far better fit of the data. How is this possible?

A first hint comes from a simple geometric argument (Fig.4). We may think of the cell state as a vector in a space of dimension *M*; at each division, the states of the daughters are transformed by the same inheritance matrix ℚ, while the noise adds a further jiggling. This implies that the horizontal similarity between same-generation cells is only degraded by the noise, while vertical similarity decays rapidly, due to the repeated irreversible transformations of the cell-state. But here is the catch: in low dimension (say, *M* = 2), the cell-state vector is bound to return close to its initial position; hence, to suppress vertical correlation at later generations, a low-dimensional model is forced to increase the noise degradation, but in so doing it degrades also the horizontal correlation, which is exactly what happens to the 2 × 2 model in Fig.3A. By contrast, in high dimension, once the cell state becomes orthogonal to the initial one, there are infinitely many other directions to escape to, so that it *never* goes back for purely dimensional reasons and there is no need to increase the noise to suppress vertical correlation. This high-dimensional decoupling between the geometric decay of the vertical correlation and the noise-controlled decay of the horizontal correlation is the key to unlock the kin paradox in full generality.

**FIG. 4.**
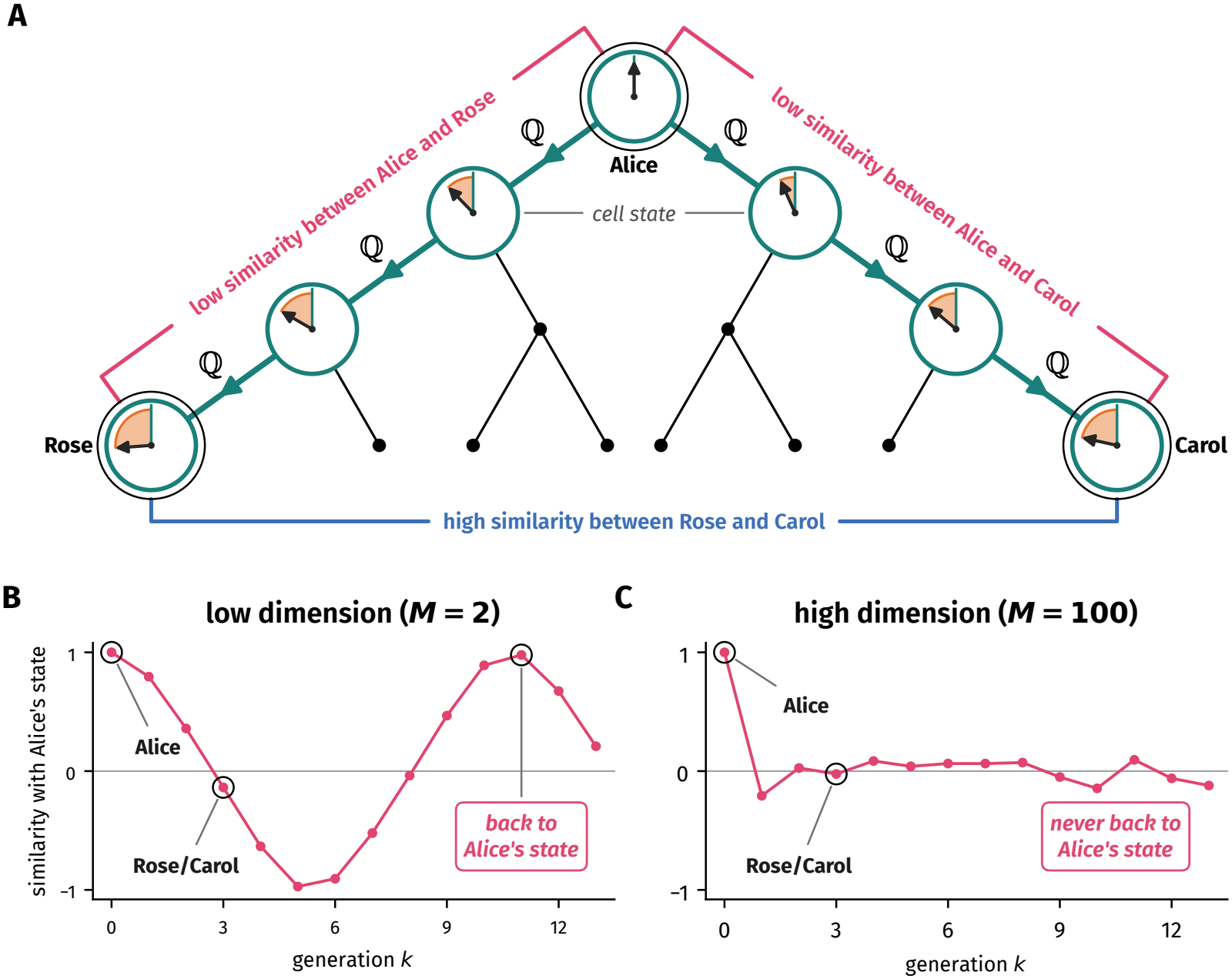
Geometric origin of the kin paradox. **(A)** Alice is the common ancestor of Rose and Carol; at each division the inheritance matrix irreversibly transforms the cell state by the same amount; Rose’s and Carol’s states both derive from applying ℚ three times, and they differ only because of the noise, so their horizontal similarity is high. Instead, the vertical similarity between Alice and Rose/Carol is low, because the cell state has changed a lot. **(B, C)** Similarity between Alice’s state vector and that of her descendants *k* generations later, measured as the cosine of the angle between vectors, for a Gaussian random matrix ℚ of dimension *M* = 2 (B) and *M* = 100 (C). In low dimension the cell state sooner or later returns close to Alice’s, so the vertical similarity cannot stay small at all genealogical distances, unless the noise itself degrades it. Instead, in high dimension there are infinitely many directions to escape to, so that the vertical similarity drops to zero after a couple of generations and never comes back up.

### From matrices to ensembles

Once we accept the idea that the cell state is truly high-dimensional, it becomes completely hopeless, and utterly unnecessary, to determine the inheritance matrix element by element: in high dimension the relevant properties of ℚ become self-averaging, i.e. shared by all matrices with the same statistical features. Therefore, it is natural to stop structuring the inheritance matrix itself and to structure instead the *ensemble* it belongs to. This is the realm of Random Matrix Theory (RMT) [23, 24]. We do not mean to imply, of course, that the actual inheritance couplings are random: they are definitely *not* random at the molecular level, but at large scale ℚ may display the same statistical properties as a random matrix: natural selection does not need to fine-tune millions of individual biochemical parameters, but rather shapes macroscopic traits [25]. RMT immediately delivers a crucial result. The degree of irreversibility of a process is quantified by its entropy production rate, *σ*, namely the average over all pairs of consecutive cell states of the log-ratio between the forward and backward probabilities [26–28]. In low dimension, *σ* depends explicitly on the elements of ℚ, hence there is not much we can say about it. On the contrary, in the high-dimensional case we demonstrate (SM Sec. 6.1.4) that the intensive entropy production rate is given by the sister–grandmother correlation gap (Fig.2),

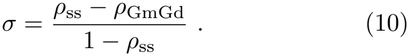

Since *σ >* 0 for any irreversible process, this gap must always be *positive*, that is *ρ*_H_(2) *> ρ*_V_(2): in high dimension, irreversibility not only causes the kin paradox, but it predicts the correct sign consistently found in *all* experimental datasets, with zero fitting parameters. This exact result for *D* = 2 suggests that the same inequality holds for other correlations; indeed, an extensive numerical survey of high-dimensional inheritance matrices ℚ shows that *ρ*_H_(*D*) *> ρ*_V_(*D*) holds for every *D*, with the only counterexamples being extremely atypical matrices with an extensive number of quasi-resonant eigenvalues (SM Sec. 7). Applied to our BMSC data, Eq. (10) gives *σ* = 0.59, corresponding to about 0.9 bits per division: each mother–daughter transmission carries nearly one bit of information about the arrow of time, namely about which of the two cells came first (SM Sec. 4.5.1).

### High-dimensional RMT models

By far the simplest ensemble for the inheritance matrix ℚ is one in which all elements *Q*_*ij*_ are zero-mean random numbers independent from each other. We can write,

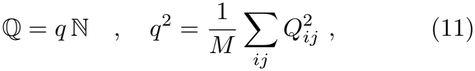

where we have singled out the mean scale of inheritance, *q <* 1, so that ℕ is a normalized Gaussian random matrix (see Methods); this is the so-called Ginibre ensemble [29]. The kin correlations for this model can be derived exactly in the limit *M* → ∞ (see SM Sec. 6.3),

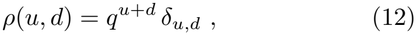

which implies that all horizontal correlations are fixed by the sisters, 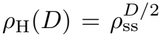, while all vertical and mixed correlations (*u* ≠ *d*) are zero. The striking result is that even this, namely the *simplest* high-dimensional RMT model, with just one parameter, fits the data significantly better than low-dimensional models with 5 and 6 parameters (see Fig.3C,D—the fit gives *q* = 0.64).

In BMSC data, though, as well as in other datasets [10, 14, 15], not all vertical and mixed correlations vanish (Fig.2). The Ginibre model therefore goes too far. To make progress, we recognize that the influence of a factor on itself (the *self-talk*) and its influence on other factors (the *cross-talk*) are distinct mechanisms; it is therefore reasonable to separate them and write,

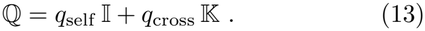

The identity matrix I represents the contribution of the self-talk to inheritance, while K is a traceless random matrix representing the cross-talk (see Methods). Notice that *q*_self_ can be either positive or negative, while *q*_cross_ is non-negative, because it multiplies a random matrix that already has entries of both signs. The kin paradox requires irreversibility, namely a non-symmetric K, which can be quantified by its *reciprocity*,

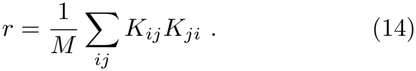

The model has therefore three parameters, (*q*_self_, *q*_cross_, *r*), and Ginibre is recovered for *q*_self_ = 0 and *r* = 0; the dynamics is reversible for *r* = 1, or—trivially—for *q*_cross_ = 0. With considerable analytical effort (see SM Sec. 6.2.2), it is possible to derive the exact expression of the correlation, *ρ*(*u, d*), in the limit *M → ∞* and use it to fit the BMSC correlation pairs, which gives (Fig.5),

**FIG. 5.**
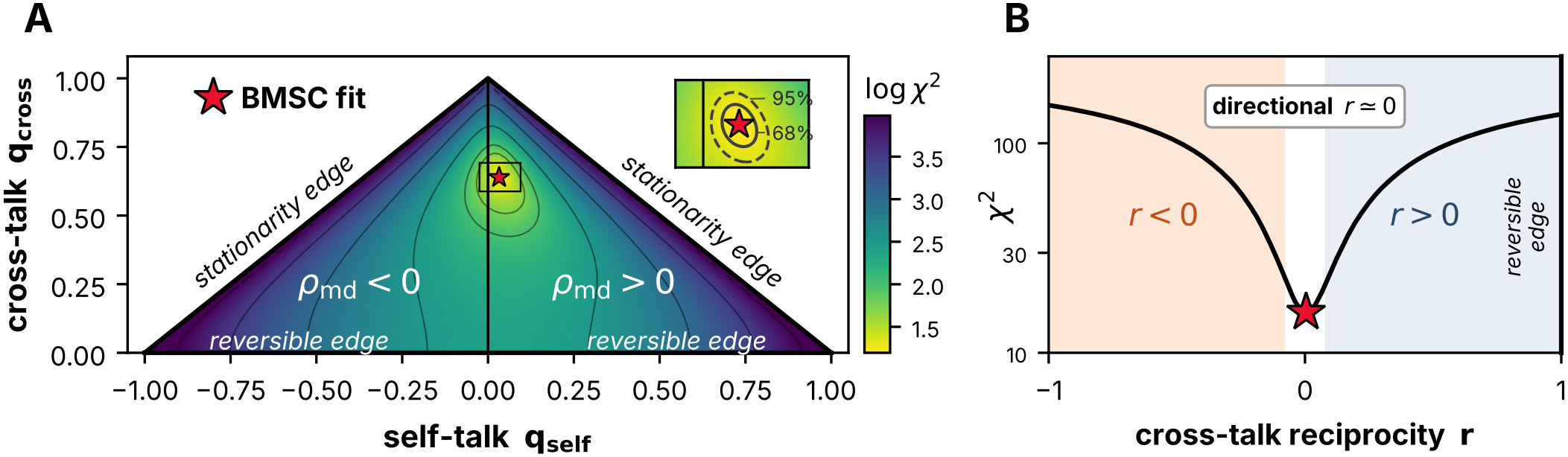
RMT Self-Cross model. To fit the model to the data we minimize the *χ*^2^ over the 26 BMSC kin correlation pairs in the parameters space. **(A)** *χ*^2^ as a function of the self-talk *q*_self_ and of the cross-talk *q*_cross_, with the reciprocity fixed at its best-fit value *r* = 0.004 (correlations computed analytically for *M* → ∞). The triangle is the stationary region, where the spectral radius of ℚ is below one (SM Sec. 6.2.1); along its bottom edge, *q*_cross_ = 0, there is no cross-talk and the dynamics is reversible. The sign of the mother–daughter correlation *ρ*_md_ is that of *q*_self_. The star is the best fit to the BMSC data: strong cross-talk; weak but non-zero and positive self-talk (the inset zooms on the boxed region around the minimum, with the 68% and 95% confidence contours). **(B)** *χ*^2^ as a function of the cross-talk reciprocity *r*, minimized over *q*_self_ and *q*_cross_ at each *r*; *r* = 1 is the reversible (symmetric) edge. The BMSC data select *r* ≃ 0, i.e. cross-talk that is neither reciprocal nor anti-reciprocal, hence likely directional, given the directed nature of biological regulatory networks.

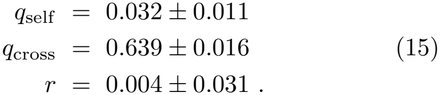

The Self-Cross model fits the BMSC data significantly better than Ginibre (raising the mother and other mixed correlations from zero, thanks to the self-talk), and decisively better than the low-dimensional models (Fig.3C,D). The kin paradox observed in such a diverse array of cell lineages can therefore be explained by three simple ingredients: first, a very high-dimensional cell state; from a practical point of view, for *M* ≳ 100 all results are indistinguishable from their infinite-dimensional limit (SM Sec. 8). Second, a hereditary cross-talk much stronger than the self-talk; the sign of *q*_self_ is dictated by that of *ρ*_md_, which may change from system to system [30]. Third, near-zero reciprocity of the cross-talk, which therefore is neither reciprocal, nor anti-reciprocal, but simply *non*-reciprocal. This last result is consistent with the largely directed nature of biological regulatory networks [31–33], where the influence of factor *i* on factor *j* is typically not matched by the influence of *j* on *i*. A consistent biological scenario (and an equally good fit) emerges by fitting the Self-Cross model to the TET21N neuroblastoma dataset of [14]: *q*_self_ = 0.091 ± 0.048, *q*_cross_ = 0.727 ± 0.032, *r* = −0.058 ± 0.042 (SM Sec. 9); weak self-talk, strong and non-reciprocal cross-talk.

### A parameter-free prediction

The Self-Cross fit lies close to *q*_self_ = 0 and *r* = 0; expanding the correlations of the model around this point yields (SM Sec. 6.4.4) *q*_self_ ≈ *ρ*_md_ (1 − *ρ*_ss_), 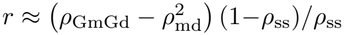 and 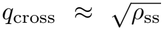, which give simplified access to the model parameters through experimental correlations that can be measured from just three generations. Remarkably, the same expansion shows (SM Sec. 6.4.4) that up to second order corrections in *q*_self_ */q*_cross_ and *r*, the model gives 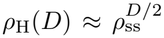: the horizontal correlation decays exponentially in *D*, at a rate set by the sisters alone, a general parameter-free prediction of the theory. To test it on existing—and typically quite limited— datasets, we can restrict it to *D* = 2 and *D* = 4, obtaining a very simple and easy-to-test prediction,

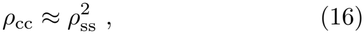

namely, cousins are just sisters squared. The regime of validity of this prediction is biologically very broad: a numerical exploration shows that (16) holds within 10% as long as |*q*_self_/*q*_cross_| < 0.2—namely 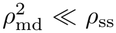, which is the kin paradox itself—and |*r*| < 0.2—a small reciprocity, which is what one expects from largely directed regulatory networks [31, 33]. Prediction (16) sharply distinguishes RMT models from the alternatives: the naïve model predicts 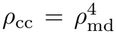, and the CSN 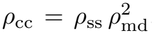, both of which, as we have seen, are terribly wrong, while the low-dimensional models do not provide parameter-free predictions, as they require fitting their parameters case by case. We tested (16) across a wide array of published datasets, ranging from bacteria to primary, immortalized and cancer mammalian cell lines (Fig.6 and Table S4 in SM Sec. 11): the prediction is satisfied within two standard errors in thirteen out of fourteen systems (it fails only for *M. smegmatis* [34], for which, however, the division times were not measured directly, but reconstructed from a fit to the single-cell growth curves). A fit of *ρ*_cc_ against 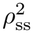 over the whole set gives slope 1.00±0.06 and intercept −0.01 ± 0.02, that is the RMT line (16) itself. It is therefore fair to say that the experimental data strongly support the RMT prediction, which—we stress again—has *no* adjustable parameters.

**FIG. 6.**
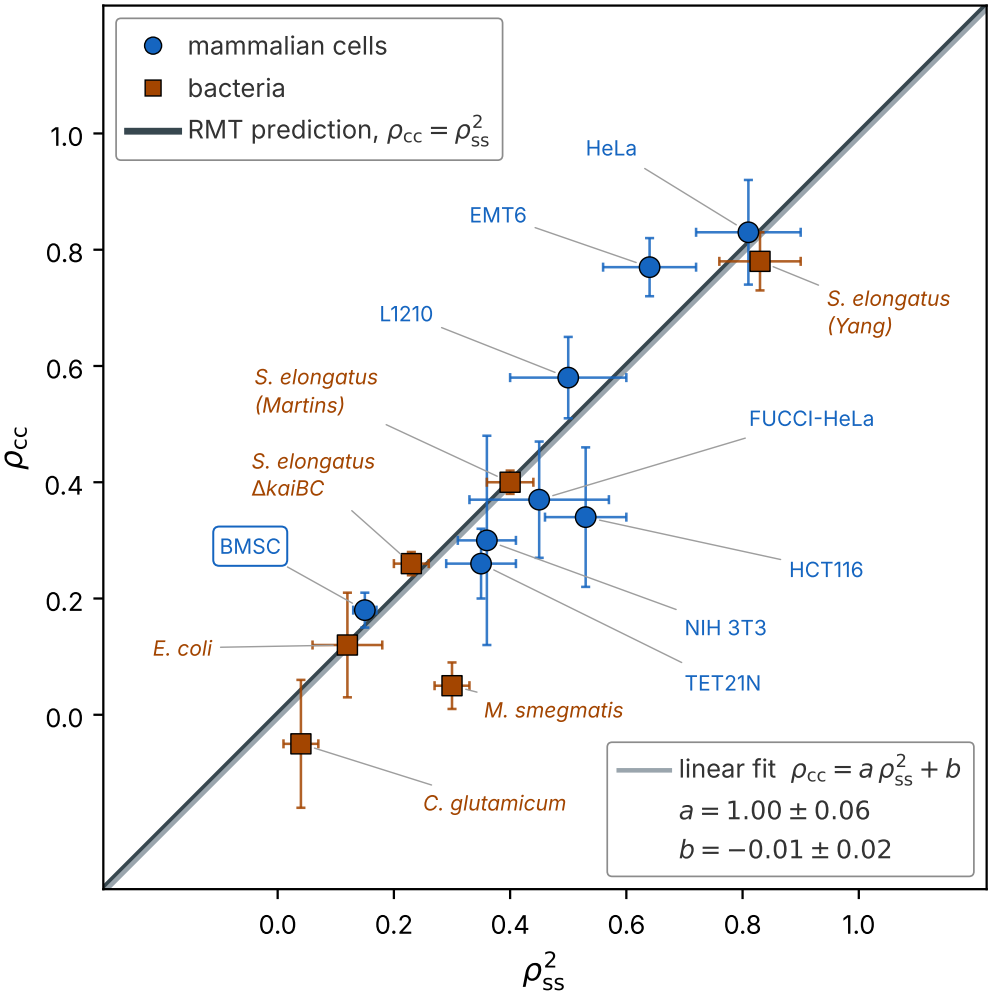
Parameter-free prediction of RMT. Cousin– cousin correlation *ρ*_cc_ of the cell-cycle time against the square of the sister–sister correlation, 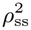, in fourteen different biological systems (see SM Sec. 11 for a full survey of the data from the literature). The dark line is the RMT prediction, 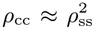, which follows from the theory with no adjustable parameters; the grey line is a weighted least-squares fit on the vertical residuals (including the outlier *M. smegmatis*). There is no significant difference between the fit to the data and the RMT prediction.

## Conclusions

By shifting the biological focus from the specific entries of the inheritance matrix to the biological properties of its ensemble, we have followed for cell-state memory the path opened by May for ecological networks [17] and by Wigner for atomic nuclei [35, 36]: the *true* couplings are not random, and yet—when the dimension of the problem is very large—the system behaves statistically as if they were, and a handful of general traits are sufficient to make precise predictions. A somewhat similar philosophy has been adopted in [37] for bacterial recovery from acute stress, although with some key differences: there, the random matrix represents molecular couplings within one cell, and only in a *disrupted* state, while in our case it represents hereditary couplings between generations, in unperturbed cells.

Although we tested our theory on the cell-cycle time, its results do not depend on the specific phenotype, but only on irreversibility and the high dimensionality of the cell-state. We have made, however, some assumptions: a stationary and linear inheritance dynamics, isotropic noise, a phenotype linear in the cell state, and no circadian forcing. We cannot exclude that some of these assumptions may be relaxed in the future; but for now, this simple framework is enough to accurately fit the BMSC dataset, which is the deepest and most precise set of kin correlations measured in mammalian cells to date.

Our results have practical consequences for the inference of hereditary dynamics from lineage data. Since the kin paradox is the fingerprint of irreversibility, horizontal and vertical correlations carry different information, and neither can be reconstructed from the other. This contrasts with the model of Ref. [5], where reversibility was assumed and horizontal correlations alone—obtainable from a snapshot of the population—were argued to determine the dynamics of the phenotype. We note, however, that Ref. [5] considers the concentration of pyoverdine in *P. aeruginosa* rather than the cell-cycle time, so that a direct comparison is not straightforward.

Irreversibility has been detected before in several biological systems—the cytoskeleton, hair bundles, flagella and other active cellular assemblies—either by testing the fluctuation–dissipation theorem [38], or by tracking two distinct traits and measuring the probability flux in their joint phase space [39–41]. The irreversibility we find here, though, is of a different nature: it does not concern proliferation, nor the real-time dynamics within one cell [42], but the hereditary dynamics along the lineage, namely how the cell-state is transmitted from one generation to the next. Moreover, it is revealed by a *single* trait, because the bifurcating lineage automatically provides a replica of the system that other methods must obtain from a second observable. In this sense the kin paradox—known for seventy years—was a measurement of irreversibility waiting to be read as such.

The RMT approach paves the way to studying other ensembles of inheritance matrices, and since RMT is a well-developed tool, several generalizations are immediately possible. A relatively easy thing to do would be to explore heterogeneities: for example, the small mean value of the self-talk that we find may be due either to most self-couplings being similarly small (the homogeneous case we consider), or to a few being large, with all the others zero (the heterogeneous case); this could be studied by drawing the diagonal elements of ℚ from some probability distribution, instead of using a constant *q*_self_. A second relevant direction to probe is finite connectivity: the models used here are fully connected—namely every factor of the mother may have an impact on every factor of the daughter—whereas in real regulatory networks each element interacts with a number of partners smaller than the full dimension of the state. In this case, connectivity would emerge as a natural new parameter, and hierarchical structures [43, 44], hubs [45, 46] and different distributions of incoming and outgoing connections could be studied within the same framework. Finally, correlated sisters’ noise can be easily accommodated within the RMT framework (SM Sec. 4.4): although it cannot generate the kin paradox on its own, it does describe a real effect, namely the fact that two sisters share part of their state at birth, and nothing prevents it from acting on top of a high-dimensional inheritance ensemble. Of course, the issue with all generalizations is whether the experimental data are deep and precise enough to select them: it seems hard to perform a significantly better fit of the BMSC data than the one provided by the Self-Cross model; hence, some non-trivial experimental effort would be required to further refine the inheritance matrix ensemble.

We close with an intriguing observation. Across mammalian systems, the intensive entropy production rate predicted by the sister-grandmother gap, Eq. (10), appears to grow with cell-cycle dysregulation: it is smallest in primary BMSCs, with 0.9 bits per division, intermediate in the immortalized fibroblasts NIH3T3, with 2.1, and largest in the two cancer lines, with 2.2 in the neuroblastoma TET21N and 4.3 in the colon carcinoma HCT116 (SM Sec. 11 and table therein). With a single datapoint for primary cells and sizeable errors this remains a mere suggestion; much more data will be needed to test it. And yet, were it confirmed, it would mean that the degree of irreversibility in cell-state inheritance gives a quantitative measure—in bits per division—of how far a cell has drifted from its normal cell-cycle control. It is, we believe, a question worth pursuing.

## Acknowledgements

We thank Enzo Branchini, Francesco Cavagna, Chiara Cammarota, Fabio Cecconi, Giulio Costantini, and Andrea Puglisi for discussions; we also thank Edo Kussell for a critical reading of the manuscript and for valuable suggestions. This work was supported by ERC Grant RG.BIO (Contract n. 785932), MIUR Grant INFO.BIO (Protocol n. R18JNYYMEY), and MIUR Grant PRIN2020 (Contract n. 2020PFCXPE-005).

## MATERIALS AND METHODS

### Time-lapse microscopy

Data were collected in 11 experiments (2023–2025). Primary human BMSCs were isolated from humerus and radius bone surgeries. Cells were plated at passages P0–P3 and grown under standard conditions [47]. We only consider single-cell derived and isolated colonies; to this aim, cells were seeded at very low density (10–20 cells/dish). Each experiment lasted between 10 and 14 days. Time-lapse was performed through a Nikon Inverted Eclipse Ti2-U phase contrast microscope, equipped with a Nikon DS-Qi2 14 bit monochrome camera, with a resolution of 16.25 megapixels, recording images at 20×, every 15– 20 minutes; the mean division time of BMSCs is 20.3 hours, median division time 17.7 hours [47].

### Cell tracking and lineage reconstruction

The tracking of individual cells was performed manually via custom software. Mitoses were identified by mitotic cell rounding. Some cells stop dividing and enter the *G*_0_ phase [47]; we tag a cell as ‘inactive’ when it has not divided within 84 hours and we stop tracking it. We keep tracking all active cells until they reach the same maximum generation, *k*_max_; this procedure avoids incurring statistical biases due to incomplete observations when working at fixed time. In our previous studies [47, 48], we performed lineage reconstruction up to *k*_max_ = 7. In this work we extended full lineage reconstruction up to *k*_max_ = 8, so that we have the cell-cycle time up to generation *k* = 7 (cells of the 8-th generation are not tracked up to their division).

### Early generations transient

Stationarity is reasonably well verified in the data (SM Sec. 1.4). The median division time of the first two generations, though, is slightly smaller than that of later generations, an effect likely due to plating. Using the whole pool of cells in our dataset, we estimated this time difference to be Δ*τ* ≈ 3.5 h (see SM Sec. 1.4). This small shift would produce an artificial bias on the correlations, not due to the inheritance process. To get rid of it, we added Δ*τ* to the division times of the first- and second-generation cells before computing the correlations. This correction lowers the *χ*^2^ of *all* models, but it does not change the model-comparison ranking of Fig.3, neither qualitatively, nor quantitatively.

### Pearson correlations from the data

For each lineage *α*, we compute the mean division time of all cells belonging to that lineage, 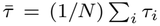, where *N* is the number of cells in the lineage, and define the fluctuation 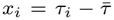. We estimate the cell-cycle variance as 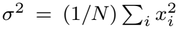. We then compute the linear correlation function for lineage *α* as,

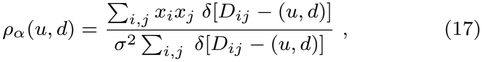

where *D*_*ij*_ represents the distance between cells *i* and *j* on the tree, and *δ*[*D*_*ij*_ − (*u, d*)] selects cell pairs with *D*_*ij*_ = (*u, d*) (SM Sec. 1.1). All quantities in the r.h.s. refer to colony *α*. In SM Sec. 1.2 we show that estimator (17) is unbiased in the asymptotic limit of infinite generations and we discuss the bias occurring for finite trees. We compute the mean correlation of a certain kin pair as the average over all the available lineages, i.e. *ρ*(*u, d*) = (1*/N*_*c*_) ∑_*α*_ *ρ*_*α*_(*u, d*), where *N*_*c*_ = 32 is the total number of lineages. Error bars are computed, for each *ρ*(*u, d*) pair, as the maximum between two independent uncertainties: the first one is the standard error of the average across different colonies; the second refers to intra-lineage fluctuations, and it is the error on the average across independent cell pairs inside the same lineage (see SM Sec. 1.3). To check the stability of the measured correlation, we performed a finite-size scaling (FSS) analysis computing *ρ*(*u, d*) using 6, 7 and 8 generations. All data points showed changes within the error bars when adding the last generation. Correlation pairs (7, *d*) and (6, 0) cannot be computed with less than 8 generations, so their stability cannot be assessed by FSS. These pairs are therefore excluded from the analysis. This gave us 26 correlation pairs in total (see SM Sec. 10 for the list).

### The multi-dimensional linear model

Model (4) is a bifurcating multivariate autoregressive process of order 1, which is stationary when the Lyapunov condition ℂ = ℚℂℚ^⊺^ + *λ*^2^I is obeyed [49], which requires the spectral radius *R*(ℚ)—i.e. the largest absolute value of the eigenvalues of ℚ—to be smaller than one (see SM Sec. 4.2). At steady state, the same-generation correlation matrix ℂ = ⟨**yy**^⊺^⟩, as well as the correlation matrix between two cells at different generations, can be computed explicitly. In this last case, the two cells are correlated because they share a common ancestor. If the first cell is *u* generations down from the common ancestor, its state can be obtained from the state of the ancestor by iterating *u* times Eq. (4); the same holds for the other cell, at distance *d* from the ancestor. Their correlation will therefore be 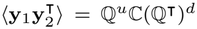 (SM Sec. 4.3). The corresponding correlation for the phenotype is 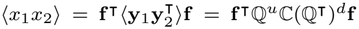 immediately leading to Eq. (6).

### Irreversibility and entropy production rate

Markovian dynamics (4) is reversible if for any pair **y, y**^*′*^ of consecutive cell states detailed balance holds [50],

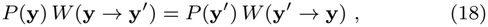

where *P* (**y**) is the stationary distribution, and *W* (**y** → **y**^*′*^) is the conditional probability to have a daughter cell in state **y**^*′*^ if the mother is in state **y**. Both these quantities can be computed explicitly from Eq. (4) (see SM Sec. 4.5), giving the reversibility condition ℚℂ= ℂℚ^⊺^. When this condition is violated, the degree of irreversibility can be quantified by the Kullback–Leibler divergence rate between the probability of a trajectory and that of its time reverse, known as the entropy production rate [28, 51, 52],

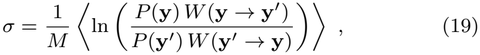

where the average is performed with the distribution of the forward process, and we normalized by the total number of degrees of freedom; *σ* is positive by construction. Using the expressions of *P* and *W* for model (4), we obtain (SM Sec. 4.5.1),

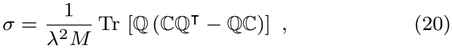

which, in the limit *M* → ∞, gives Eq. (10) (SM Sec. 6.1.4).

### The Self-Cross Model

In the Self-Cross RMT model the inheritance matrix is written as,

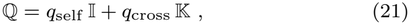

and the explicit expressions of the self and cross-talk, given the inheritance matrix ℚ, are,

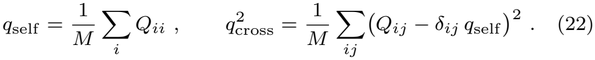

The reciprocity of the cross-talk, *r* = (1*/M*) ∑_*ij*_ *K*_*ij*_ *K*_*ji*_, can be made an explicit parameter of the model by decomposing the cross-talk into its symmetric and antisymmetric parts,

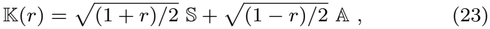

where S and A are symmetric and antisymmetric Gaussian random matrices with zero mean and variance 1*/M* (the square-root mixing guarantees that K too has variance 1*/M*); in this way the cross-talk K belongs to the elliptic RMT ensemble [53], used to generalize May’s stability criterion to ecosystems with correlated interactions [54]. The Ginibre model is recovered for *q*_self_ = 0 and *r* = 0, in which case K(*r* = 0) = N, with 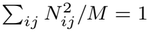, whereas *q*_cross_ = *q*. In the Self-Cross model, for *r* ≈ 0, the spectral radius of the inheritance matrix is |*q*_self_ | + *q*_cross_ *<* 1, which in the Ginibre case simplifies to *q* = *q*_cross_ *<* 1 (for the general expression of the spectral radius see SM Sec. 6.2.1).

### Model fitting and model comparison

We fitted all models using a weighted chi-squared minimization procedure, via bounded nonlinear least-squares algorithms (`scipy.optimize.least_squares` and the Julia package `LsqFit.jl` [55]), under the appropriate constraints on the parameters ensuring stationarity. The Lyapunov equation has been solved using the routine `scipy.linalg.solve_discrete_lyapunov`. For the 2 × 2-CSN and RMT models all initial conditions led to the same fit.

On the other hand, the KCCM fit is highly dependent on the initial conditions; hence, optimization was initialized on 8 ·10^5^ random extractions of the parameters and the solution with the lowest *χ*^2^ was retained as best fit. The uncertainties on the best-fit parameters have been estimated from the curvature of the *χ*^2^ at its minimum. To compare different models, we used the relative likelihood with respect to the best model, from the goodness of fit only, 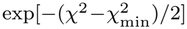, and penalized for the number of parameters *p*, exp[−(AICc−AICc_min_)*/*2], with the small-sample corrected Akaike criterion [56] AICc = *χ*^2^ + 2*p* + 2*p*(*p* + 1)*/*(*n* − *p* − 1) and *n* = 26.

## Footnotes

1 Stationarity requires the spectral radius of ℚ to be smaller than one (SM Sec. 4.2).

2 The fact that detailed balance implies *ρ*(*u, d*) = *h*(*u* +*d*) was also noted in the completely different context of eternal cosmological inflation [21].

